# Chia Oil-Derived α-Linolenic Acid Supports Brain Docosahexaenoic Acid Concentrations with Turnover Approaching That of Preformed DHA in Mice

**DOI:** 10.64898/2026.11.25.769228

**Authors:** Brinley J. Klievik, Aidan D. Tyrrell, Chuck T. Chen, Sandra Gillot, Carolina Chica Castañeda, Adam H. Metherel, Richard P. Bazinet

**Affiliations:** Department of Nutritional Sciences, Temerty Faculty of Medicine, University of Toronto, 1 King’s College Circle, Toronto, Ontario, Canada, M5S 1A8; Department of Nutrition, Research & Development, Benexia S.A., Luis Pasteur 5850, Office 403, Vitacura, Santiago, RM, Chile

**Keywords:** Alpha-linolenic acid, Docosahexaenoic acid, Chia oil, Brain, Turnover, Compound-specific isotope analysis

## Abstract

α-Linolenic acid (ALA) is a dietary precursor of docosahexaenoic acid (DHA) but estimates of its conversion to DHA generally rely on circulating measurements rather than brain DHA turnover. We investigated whether increasing dietary chia oil-derived ALA supports brain DHA concentrations and turnover compared with preformed DHA from fish oil. Male C57BL/6J mice received diets containing 0.2%, 0.9%, 1.8%, 4.5%, or 9% ALA, or a reference diet containing 1.8% ALA and 0.9% DHA, expressed as percentages of total dietary fat. After six weeks, mice were switched to corresponding diets enriched with uniformly carbon-13-labelled ALA or, for the reference group, labelled DHA. Mice were euthanized over 168 days; DHA concentrations and carbon isotope signatures were measured in plasma, liver, and brain to estimate DHA turnover. Brain DHA concentrations in the 1.8%, 4.5%, and 9% ALA groups were not significantly different from the reference group at any time point. At 9% ALA, DHA half-lives were 15.7, 11.7, and 70.6 days in plasma, liver, and brain, respectively, versus 15.1, 7.2, and 55.4 days in the reference group. Estimated DHA loss rates reached 78%, 51%, and 76% of reference values, respectively, despite estimated dietary ALA conversion to plasma DHA remaining below 0.5%. Higher dietary ALA intakes supported brain DHA concentrations and turnover, suggesting that ALA-derived DHA may contribute to brain DHA maintenance when preformed DHA intake is limited.

**Highlights:**

- Chia-derived ALA supported brain DHA concentrations without preformed DHA
- Brain DHA turnover approached the DHA reference at the highest ALA intake
- Brain DHA loss at 9% dietary ALA reached 76% of the DHA reference value
- Plasma ALA-to-DHA fractional conversion remained below 0.5%
- Compound-specific isotope analysis quantified tissue DHA turnover

## 1. Introduction

Docosahexaenoic acid (DHA; 22:6n-3) is a long-chain omega-3 polyunsaturated fatty acid (PUFA) that is highly enriched in the brain and plays an important role in neuronal structure and function. In addition to being obtained preformed from the diet, DHA can also be synthesized from the essential plant-derived omega-3 fatty acid α-linolenic acid (ALA; 18:3n-3) (1, 2). Dietary ALA is obtained primarily from plant sources, including chia seeds, flaxseed, walnuts, and vegetable oils, whereas preformed DHA is obtained largely from fish and other seafood, as well as algal oils. The reliance on marine sources for preformed DHA has also raised sustainability concerns (3), further increasing interest in the potential contribution of plant-derived ALA to DHA requirements. Following ingestion, dietary ALA is absorbed and transported to peripheral tissues, with the liver serving as a major site of ALA metabolism (1). In the liver, ALA undergoes a series of desaturation and elongation reactions through longer-chain n-3 PUFA intermediates, ultimately resulting in DHA synthesis (2). Newly synthesized DHA can be esterified, packaged into lipoproteins, and secreted into the circulation where it becomes available for uptake by peripheral tissues, including the brain (1, 2, 4, 5). Therefore, dietary ALA represents a potential source of brain DHA (2, 4–6).

Typical dietary ALA intakes in North America are approximately 1,000-2,000 mg/day, although intakes approaching 5,000 mg/day or greater have been reported (7, 8). In contrast, average dietary DHA intake is considerably lower, at approximately 60 mg/day (8), particularly among individuals consuming plant-based diets who rely primarily on ALA as their source of omega-3 fatty acids (8, 9). Despite this, the prevailing view is that ALA contributes minimally to brain DHA due to its apparently low conversion efficiency to DHA (1, 10, 11). However, much of the evidence supporting this view comes from stable-isotope studies that estimated the fractional conversion of ALA to DHA based on the appearance of labelled DHA in blood (12–16), compartmental modeling (17–20), and single-sample measurements (21). While these methods provide information on the appearance of DHA in circulation and estimates of ALA-to-DHA conversion, they do not directly assess DHA turnover within the brain (1). Importantly, serum-based estimates of ALA-to-DHA conversion have been shown to substantially underestimate whole-body DHA synthesis in mice, with estimates of approximately 0.2% based on serum compared with 9.5% for the whole body (22). These findings suggest that estimates based on circulating DHA may underestimate whole-body DHA synthesis by approximately 48-fold. Furthermore, studies assessing brain DHA status have often relied on static measurements of tissue DHA concentration, which do not capture the dynamic nature of the DHA pool. DHA turnover reflects the continuous loss and replacement of DHA within a tissue lipid pool (23). As DHA is lost from the tissue pool, it must be replaced by DHA acquired either directly from the diet or through endogenous synthesis from ALA. Thus, although tissue DHA concentrations may remain relatively constant over time, the underlying DHA pool is continuously being replaced and recycled. Consequently, measurements of DHA concentration alone may not fully capture the contribution of dietary ALA to maintaining brain DHA.

To address this limitation, our laboratory has developed a method to directly measure fatty acid turnover using compound-specific isotope analysis (CSIA) performed by gas chromatography-combustion-isotope ratio mass spectrometry (GC-C-IRMS) (23–26). This highly precise technique allows DHA kinetics to be assessed by tracking changes in the isotopic signature of tissue DHA pools over time following the introduction of stable isotope-labelled fatty acids. Using this methodology, our group has demonstrated that tissue DHA concentrations can remain relatively stable despite continuous DHA turnover (23, 24), highlighting the importance of assessing DHA turnover in addition to tissue concentration when evaluating the contribution of dietary fatty acids to DHA metabolism. Our laboratory has also developed an isotope-spiking approach using ¹³C-enriched fatty acids to measure DHA turnover when sufficient differences in natural-abundance isotopic signatures are not available (23, 24).

Notably, DHA turnover in the brain is relatively slow compared with peripheral tissues (24, 25, 27–30). Accordingly, DHA turnover by the adult human brain is relatively modest, estimated at approximately 2.4-3.8 mg/day (1, 31). Based on typical dietary ALA intakes, it has been estimated that conversion of only approximately 0.14-0.22% of dietary ALA to DHA would be required to match this brain DHA uptake rate assuming all newly synthesized DHA was available for brain uptake (1). Therefore, even relatively small amounts of DHA synthesized from ALA may contribute to maintaining the brain DHA pool.

This study aimed to determine whether increasing dietary ALA intake could support brain DHA concentration and turnover relative to a supplemental dose of preformed DHA. Brain DHA turnover rate was the primary outcome, while liver and plasma were assessed to provide additional insight into peripheral DHA metabolism and availability. Five dietary ALA doses were prepared using chia oil as a source of ALA and compared with a reference diet containing both chia-derived ALA and preformed DHA from fish oil.

This approach allowed the contribution of dietary ALA to brain DHA maintenance to be evaluated beyond conventional estimates of fractional ALA-to-DHA conversion, with the findings demonstrating greater support of brain DHA concentration and turnover at higher ALA intakes.

## 2. Methods

### 2.1 Materials

The fatty acid internal standard, docosatrienoic acid (22:3n-3) ethyl ester, and gas chromatography (GC) reference standard (GLC-462) were purchased from Nu-Chek Prep Inc. (Elysian, MN). Chia seed oil, used as the dietary source of ALA, was generously provided by Benexia®, Chile. Fish-derived DHA, purchased from Nu-Chek Prep Inc., was used as the source of preformed dietary DHA in the reference group. Uniformly ^13^C-labelled ALA (U-¹³C-ALA; ethyl ester) was purchased from Cambridge Isotope Laboratories, Tewksbury, MA, USA. Uniformly ^13^C-labelled DHA (U-^13^C-DHA; methyl ester) was kindly provided by Dr. Stephen Cunnane (Université de Sherbrooke, Sherbrooke, Quebec, Canada).

For isotopic analysis, the reference materials USGS70, USGS71, and USGS72 were obtained from the U.S. Geological Survey Reston Stable Isotope Laboratory (Reston, VA, USA). Boron trifluoride in methanol (14%) was purchased from Sigma-Aldrich (St. Louis, MO, USA). All solvents used were American Chemical Society or high-performance liquid chromatography (HPLC) grade and were purchased from either MilliporeSigma (Mississauga, ON, Canada) or Fisher Scientific (Ottawa, ON, Canada).

### 2.2 Animals

The University of Toronto Animal Ethics Committee approved the experimental animal protocol (protocol #20013205), which was conducted in accordance with the policies and guidelines of the Canadian Council on Animal Care and the Regulations under Ontario’s Animals for Research Act. The animal facility maintained standard conditions in a temperature-controlled (21°C) environment under a 14 h light/10 h dark cycle. Throughout the study, food and water were available *ad libitum*, and substantial care was taken to minimize animal suffering.

A total of 216 twenty-eight-day-old male C57BL/6J mice were obtained from The Jackson Laboratory and acclimated for 1 week upon arrival. Following acclimation, mice were randomly assigned to one of six experimental diets: a reference diet containing 1.8% ALA and 0.9% DHA or diets containing 0.2%, 0.9%, 1.8%, 4.5%, or 9% ALA as a percentage of total dietary fat (Figure 1). Following equilibration for 6 weeks, the ALA-only diets were enriched with U-¹³C-ALA to enable measurement of ALA-derived DHA kinetics, while the reference diet was enriched with U-¹³C-DHA to measure DHA-to-DHA kinetics. The fatty acid composition of each diet was maintained following the isotope switch.

**Figure 1.**
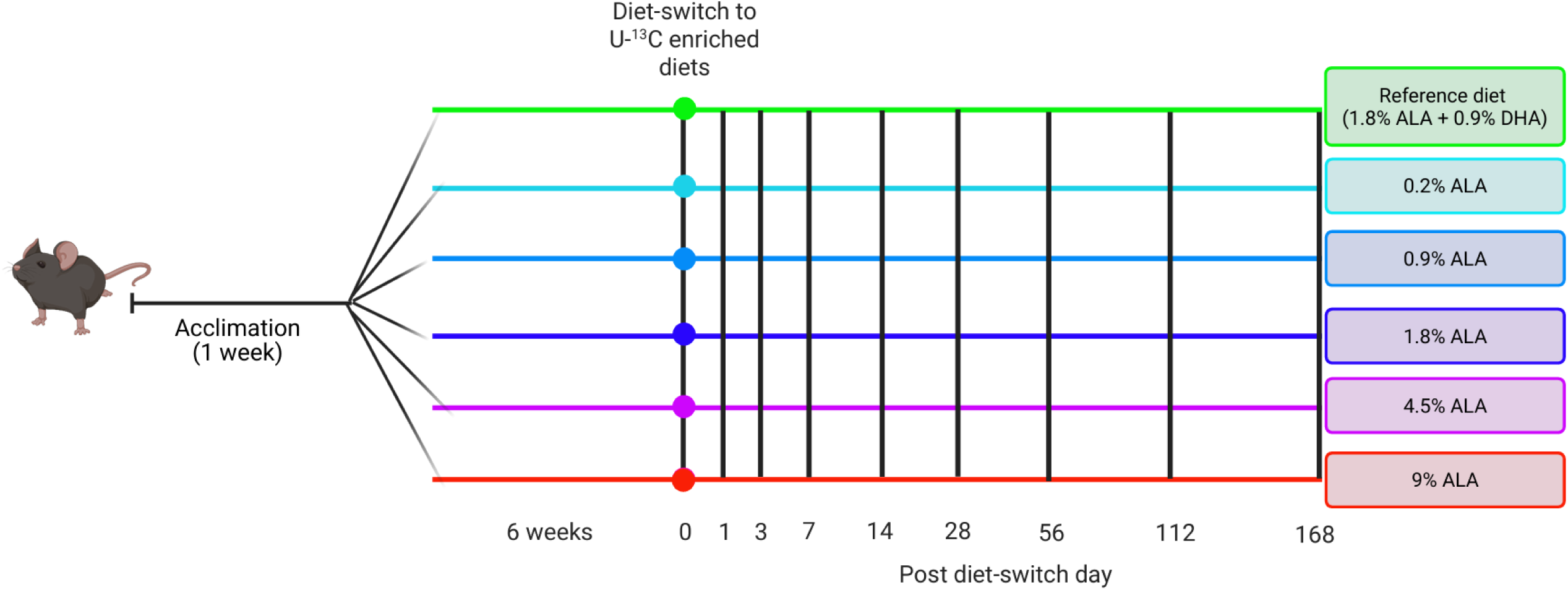
Diet-switch experimental study design schematic. Following a one-week acclimation period, male C57BL/6J mice were randomly assigned to one of six experimental diets: a reference diet containing 1.8% ALA from chia oil and 0.9% DHA from fish oil, or diets containing 0.2%, 0.9%, 1.8%, 4.5%, or 9% ALA from chia oil as a percentage of total dietary fat. Mice were equilibrated to their respective diets for 6 weeks prior to the isotope switch. Following equilibration, mice were switched to corresponding diets containing U-¹³C-ALA, while mice consuming the reference diet were switched to a corresponding diet containing U-¹³C-DHA. Mice (*n* = 4 per diet per time point) were euthanized at 1, 3, 7, 14, 28, 56, 112, and 168 days post-diet switch. A separate group of mice (*n* = 4 per diet) was euthanized prior to the isotope switch for baseline measurements. ALA, α-linolenic acid; DHA, docosahexaenoic acid; U-¹³C, uniformly ¹³C-labelled. Created with BioRender.com.

Four mice from each dietary group were euthanized at baseline (day 0), prior to the isotope switch, with subsequent groups euthanized at 1, 3, 7, 14, 28, 56, 112, and 168 days following the switch. Under isoflurane anesthesia, blood was collected from the left ventricle, followed by intracardiac perfusion with phosphate-buffered saline (PBS) to remove residual blood from the tissues. Tissues were collected, flash-frozen in liquid nitrogen, and stored at -80°C until biochemical analysis. Although four mice were sampled per dietary group at each time point, plasma sample availability was occasionally reduced due to insufficient blood volume or clotting during collection and processing.

### 2.3 Diets

Six experimental diets were formulated from the AIN-93G diet (Dyets Inc., Bethlehem, PA). All diets were isocaloric and contained approximately 10% fat, 60% carbohydrate, 20% protein, and 5% insoluble fiber by weight, with the remaining diet consisting of vitamin and mineral mixtures and other components of the AIN-93G formulation, which has been used in previous CSIA studies (23, 24). Five ALA diets were formulated to contain 0.2%, 0.9%, 1.8%, 4.5%, or 9% ALA as a percentage of total dietary fat corresponding to approximate human dietary ALA intakes of 0.1, 0.5, 1.0, 2.5, and 5.0 g/day, respectively. A reference diet containing 1.8% ALA and 0.9% DHA as a percentage of total dietary fat was included to provide a supplemental dose of preformed DHA, corresponding to an approximate human intake of 0.5 g/day. Chia seed oil was used as the dietary source of ALA (chia-ALA provided by Benexia S.A.), while fish oil provided the preformed DHA (fish-DHA). Increasing amounts of chia seed oil were incorporated into the diets to achieve the respective ALA concentrations while maintaining a total dietary fat content of 10%. Background oils consisted of safflower oil and fully hydrogenated coconut oil and were adjusted accordingly to maintain equivalent total fat content across diets. Chia seed oil and the DHA source were spiked with U-¹³C-ALA and U-¹³C-DHA, respectively, at approximately 0.06% (w/w, relative to the total oil mixture) at the University of Toronto. The isotopically enriched oils were subsequently sent to Dyets Inc. for incorporation into their respective experimental diets.

The fatty acid compositions and δ¹³C signatures of the experimental diets were measured in triplicate by gas chromatography-flame ionization detection (GC-FID) and gas chromatography-combustion-isotope ratio mass spectrometry (GC-C-IRMS), respectively, and are presented for the post-switch labelled diets in Table 1 and the pre-switch non-labelled diets in Supplemental Table S1.

**Table 1.** Fatty acid composition and δ¹³C signatures of the post-switch U-¹³C-enriched experimental diets.

| Fatty acid | Reference diet<br>(1.8% ALA + 0.9% DHA) | (0.2% ALA) | (0.9% ALA) | (1.8% ALA) | (4.5% ALA) | (9% ALA) |
|---|---|---|---|---|---|---|
| 10:0 | 0.41 ± 0.07 | 0.25 ± 0.09 | 1.43 ± 0.51 | 0.49 ± 0.15 | 1.1 ± 0.39 | 0.32 ± 0.13 |
| 12:0 | 24.85 ± 0.3 | 24.63 ± 1.39 | 27.85 ± 0.93 | 25.7 ± 0.84 | 24.61 ± 1.07 | 19.47 ± 1.06 |
| 14:0 | 13.44 ± 0.05 | 14.6 ± 0.09 | 13.69 ± 0.2 | 13.75 ± 0.05 | 12.24 ± 0.17 | 10.83 ± 0.03 |
| 15:0 | 0.04 ± 0 | 0.04 ± 0 | 0.04 ± 0 | 0.04 ± 0 | 0.04 ± 0 | 0.04 ± 0 |
| 16:0 | 10.57 ± 0.04 | 11.23 ± 0.25 | 10.36 ± 0.2 | 10.63 ± 0.14 | 10.09 ± 0.2 | 10.04 ± 0.1 |
| 17:0 | 0.02 ± 0 | 0.02 ± 0 | 0.01 ± 0 | 0.01 ± 0 | 0.01 ± 0 | 0.02 ± 0 |
| 18:0 | 9.29 ± 0.04 | 10.04 ± 0.23 | 9.17 ± 0.19 | 9.35 ± 0.15 | 8.55 ± 0.19 | 8.05 ± 0.12 |
| 20:0 | 0.25 ± 0 | 0.25 ± 0.01 | 0.24 ± 0.01 | 0.25 ± 0 | 0.24 ± 0.01 | 0.26 ± 0 |
| 22:0 | 0.11 ± 0 | 0.12 ± 0 | 0.11 ± 0 | 0.11 ± 0 | 0.11 ± 0 | 0.12 ± 0 |
| 24:0 | 0.07 ± 0 | 0.08 ± 0 | 0.08 ± 0 | 0.08 ± 0 | 0.08 ± 0 | 0.09 ± 0 |
| ***SFAs*** | *59.06 ± 0.25* | *61.26 ± 0.89* | *62.98 ± 0.84* | *60.41 ± 0.65* | *57.08 ± 0.9* | *49.23 ± 0.94* |
| 14:1 | 0.02 ± 0 | 0.02 ± 0 | 0.02 ± 0 | 0.02 ± 0 | 0.03 ± 0 | 0.02 ± 0 |
| 16:1n-7 | 0.1 ± 0 | 0.11 ± 0 | 0.1 ± 0 | 0.1 ± 0 | 0.1 ± 0 | 0.11 ± 0 |
| 16:1n-9 | 0.02 ± 0 | 0.01 ± 0 | 0.02 ± 0 | 0.01 ± 0 | 0.02 ± 0 | 0.02 ± 0 |
| 18:1n-7 | 0.36 ± 0 | 0.36 ± 0.01 | 0.33 ± 0 | 0.36 ± 0.01 | 0.38 ± 0 | 0.44 ± 0.01 |
| 18:1n-9 | 6.15 ± 0.03 | 6.22 ± 0.16 | 5.83 ± 0.13 | 6.1 ± 0.1 | 6.21 ± 0.13 | 6.8 ± 0.1 |
| 20:1n-9 | 0.08 ± 0 | 0.08 ± 0 | 0.07 ± 0 | 0.05 ± 0.02 | 0.08 ± 0 | 0.09 ± 0 |
| 22:1n-9 | 0.01 ± 0 | 0.01 ± 0 | 0.02 ± 0.01 | 0.01 ± 0 | 0.02 ± 0 | 0.01 ± 0 |
| 24:1n-9 | 0.06 ± 0 | 0.04 ± 0.02 | 0.05 ± 0 | 0.04 ± 0.02 | 0.06 ± 0 | 0.06 ± 0 |
| ***MUFAs*** | *6.8 ± 0.03* | *6.85 ± 0.19* | *6.45 ± 0.14* | *6.7 ± 0.12* | *6.9 ± 0.14* | *7.55 ± 0.11* |
| 18:2n-6 | 30.84 ± 0.21 | 31.53 ± 0.7 | 29.43 ± 0.67 | 30.59 ± 0.49 | 30.59 ± 0.65 | 32.27 ± 0.61 |
| 20:2n-6 | 0.02 ± 0 | 0.02 ± 0 | 0.01 ± 0 | 0.01 ± 0 | 0.02 ± 0 | 0.02 ± 0 |
| ***n-6 PUFAs*** | *30.85 ± 0.21* | *31.55 ± 0.7* | *29.44 ± 0.67* | *30.6 ± 0.49* | *30.6 ± 0.65* | *32.29 ± 0.61* |
| 18:3n-3 | 2.31 ± 0.01 | 0.34 ± 0.01 | 1.13 ± 0.02 | 2.27 ± 0.04 | 5.41 ± 0.12 | 10.94 ± 0.21 |
| *δ<sup>13</sup>C 18:3n-3* | *-36.51 ± 0.69* | *-18.98 ± 2.20* | *-7.88 ± 0.67* | *-6.31 ± 0.17* | *-3.25 ± 0.61* | *-3.26 ± 0.35* |
| 20:5n-3 | 0.02 ± 0 | 0.02 ± 0 | 0.02 ± 0 | 0.02 ± 0 | 0.02 ± 0 | 0.02 ± 0 |
| 22:6n-3 | 0.98 ± 0.01 | 0 ± 0 | 0 ± 0 | 0 ± 0 | 0 ± 0 | 0 ± 0 |
| *δ<sup>13</sup>C 22:6n-3* | *+13.81 ± 0.53* | N/A | N/A | N/A | N/A | N/A |
| ***n-3 PUFAs*** | *3.3 ± 0.02* | *0.36 ± 0.01* | *1.14 ± 0.03* | *2.29 ± 0.04* | *5.43 ± 0.11* | *10.95 ± 0.21* |

Fatty acid composition is expressed as relative percent of total fatty acids and δ<sup>13</sup>C signatures are expressed in milliUrey (mUr). Values are presented as means ± SE from triplicate measurements. ALA, α-linolenic acid; DHA, docosahexaenoic acid; MUFA, monounsaturated fatty acid; PUFA, polyunsaturated fatty acid; SFA, saturated fatty acid; δ<sup>13</sup>C, carbon-13 isotopic signature; U-<sup>13</sup>C, uniformly <sup>13</sup>C-labelled; N/A, not applicable.

### 2.4 Lipid extraction and transesterification

Total lipids were extracted from experimental diets, brain, liver, and plasma using modified methods adapted from Folch, Lees, and Sloane Stanley (24, 32). Experimental diets were analyzed in triplicate, with approximately 100 mg of each diet weighed for lipid extraction. Brain and liver tissues were pulverized using a tissue pulverizer (Cole-Parmer; item no. RK-36903-05) pre-cooled with liquid nitrogen. The pulverizer was re-chilled in liquid nitrogen for 3 min prior to every sixth tissue. Approximately 70 mg of brain (left half) and 100 mg of liver were weighed into test tubes. Plasma (50 µL) was used for total lipid extraction.

Total lipids from diets, brain, and liver were extracted using 2:1 chloroform:methanol containing a known mass of docosatrienoic acid ethyl ester internal standard (22:3n-3; Nu-Chek Prep Inc.) for fatty acid quantification. Samples were left in the extraction solvent at room temperature for 48 h, after which 1.75 mL of 0.88% potassium chloride solution was added to induce phase separation. The lipid-containing chloroform phase was isolated for subsequent analysis. Plasma lipids were extracted using the same methodology; however, plasma samples were vortexed immediately following the addition of extraction solvent and were not subjected to the 48-h extraction period.

All samples were transesterified to fatty acid methyl esters (FAMEs) using methods adapted from Morrison and Smith (33). A portion of the total lipid extract from diets, brain, and liver and the entire lipid extract from plasma were dried under nitrogen. The dried lipid extracts were reconstituted with 300 µL of hexane, followed by the addition of 1 mL of 14% boron trifluoride (BF₃) in methanol (MilliporeSigma, Burlington, MA). Samples were vortexed and incubated at 100°C for 1 h. Following cooling to room temperature, 1 mL of Milli-Q water and 1 mL of hexane were added. Samples were vortexed and centrifuged at 500 × *g* to induce phase separation. The upper hexane layer containing the FAMEs was transferred to clean culture tubes and dried under nitrogen. Samples were subsequently reconstituted in 100 µL of heptane and transferred to GC vials with inserts for analysis.

### 2.5 Fatty acid methyl ester quantification

As previously described (34), FAMEs were quantified via GC-flame ionization detection (GC-FID) using a SCION 8300 GC (SCION Instruments, Goes, NL) equipped with a DB-FFAP 15 m × 0.10 mm i.d. × 0.10 μm film thickness, nitroterephthalic acid modified, polyethylene glycol, capillary column (J&W Scientific from Agilent Technologies, Mississauga, ON). One microliter of FAME mixture was introduced into the injector with the SCION 8400 Pro autosampler. The injector was heated to 250°C, with split ratios of 60:1 for the experimental diets, brain, liver, and plasma. The column oven temperature was programmed initially at 150°C for 0.25 min followed by a temperature increase of 35°C/min to 200°C and then 4°C/min to 225°C with a 2.07 min hold time. Finally, the temperature was increased at a rate of 80°C/min to 245°C and maintained at this temperature for 13 min. The FID detector was set at 300°C. Air and nitrogen make-up gas flow rates were 300 and 30 mL/min, respectively. FID sampling frequency was set at 100 Hz. The identity of chromatogram peaks was determined by comparing the peak retention times to an external mixed FAME standard (GLC-462; Nu-Chek Prep) using Compass CDS software. Concentrations of individual FAMEs were quantified by comparing the area under the curve of each FAME peak to that of the internal standard (22:3n-3) and were corrected for the internal standard mass and the tissue weight or plasma volume.

### 2.6 Compound-specific isotope analysis

The δ¹³C signatures of FAMEs in experimental diets, brain, liver, and plasma were determined by GC-C-IRMS. FAMEs (1–3 μL) were injected onto a 100 m, 0.25 mm i.d., 0.20 μm film thickness; Supelco SP-2560 (by Sigma-Aldrich) capillary column in a Thermo Scientific Trace 1310 GC interfaced to a MAT 253 IRMS (Thermo Finnigan MAT, Bremen, Germany) via a GC IsoLink II combustion interface (Thermo Scientific) using a TriPlus RSH autosampler (Thermo Fisher Scientific). Complete separation was achieved with the following program: initial temperature of 60°C with an immediate ramp of 15°C/min to 180°C with no hold, followed by a 1.5°C/min ramp to 240°C with an 18-min hold for a total run time of 66 min. The carrier flow rate was set to 1.2 mL/min, yielding baseline resolutions of analyte peaks of interest. With helium as the carrier gas, the GC effluent was swept to a Thermo Fisher Scientific GC IsoLink II combustion interface at 1000°C, with nickel and copper catalysts, and the MAT 253 IRMS (Thermo Fisher Scientific) was interfaced via a ConFlo IV (Thermo Fisher Scientific) continuous-flow interface. Prior to entering the IRMS ion source (DuPont, Wilmington, DE), the CO_2_ gas produced by quantitative combustion of isolated analytes was dried by flowing gas through a Nafion dryer.

### 2.7 Carbon isotope ratio normalization and methyl corrections

Using multipoint linear normalization similar to previously described methods (26, 35), all carbon isotope ratios were normalized with consensus-validated 20-carbon FAME reference materials USGS70, USGS71, and USGS72 (Reston Stable Isotope Laboratory). In USGS70, USGS71, and USGS72, consensus-derived carbon isotope ratios are −30.53 mUr, −10.50 mUr, and −1.54 mUr, respectively and are expressed relative to Vienna Pee Dee Belemnite (VPDB) on a scale normalized to primary reference materials NBS 19 and LSVEC (36). Under similar analytical conditions to the analyzed samples, reference materials were injected twice throughout each batch of samples analyzed by GC-C-IRMS. Based on the measured and accepted δ^13^C values of reference materials, linear regression lines were used to generate normalizing equations for each batch of samples. *R*^2^ values for all equations were ≥0.9998. CO_2_ gas produced through the combustion of sample material or specific organic analytes is measured by IRMS, which cannot distinguish between derivatized carbon units added to fatty acids during transmethylation. By using the following mass balance equation, methyl corrections were performed to account for the contribution of derivatized carbon units to measured carbon isotope ratios, in order to report true values.

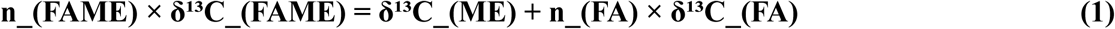

Carbon isotope composition was expressed as δ¹³C relative to VPDB, calculated as δ¹³C = [(R__sample_/R__VPDB_) − 1] × 1,000, where R represents the ¹³C/¹²C ratio. Values were reported in milliUrey (mUr).

The subscripts FAME, ME, and FA are the measured carbon isotope ratios of fatty acid methyl esters, methyl groups, and fatty acids, respectively, where n refers to the number of moles of carbon in the corresponding molecules. nFAME and nFA are equal to 23 and 22, respectively, for methyl corrections of measured DHA carbon isotope ratios. In each batch of samples, the carbon isotope ratios of the methyl group were determined using methylated and free heptadecanoic acid standards (Nu-Chek Prep Inc.). The carbon isotope signature of the methyl group was -40.5 mUr.

### 2.8 Statistical analyses and calculations

Fatty acid concentration data are expressed as means ± SE, whereas kinetic parameters are reported as best-fit estimates with their corresponding 95% confidence intervals. The sample size was four mice per dietary group per time point. DHA concentrations in plasma, liver, and brain, along with supplementary measurements of EPA and DPA n-3 concentrations, were analyzed using two-way analysis of variance (ANOVA), with dietary group and time as factors and significance determined at *p* < 0.05. Following a significant diet × time interaction for DHA concentration, Dunnett’s multiple-comparisons test was used to compare each chia-ALA group (0.2%, 0.9%, 1.8%, 4.5%, and 9% ALA) with the fish-DHA-containing reference group within each time point.

Tissue δ¹³C-DHA signatures following the isotope switch were plotted over time and modeled using a one-phase exponential decay function to generate a curve of best fit:

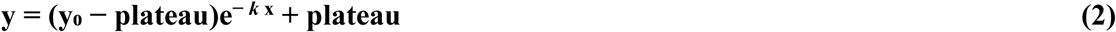

where y₀ represents the fitted value at time zero, plateau represents the fitted value at infinite time, and *k* represents the turnover rate constant. DHA half-lives were calculated from the fitted rate constant using the following equation:

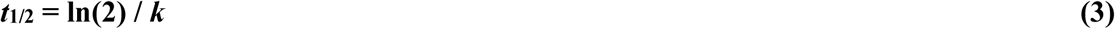

Differences in DHA half-lives among dietary groups were assessed using global extra sum-of-squares F-tests comparing one-phase exponential decay models with half-lives constrained to be shared or allowed to differ among dietary groups. When a significant overall difference was detected, pairwise extra sum-of-squares F-tests were performed to compare each chia-ALA-only dietary group with the fish-DHA-containing reference group. Statistical significance was determined at p < 0.05, without adjustment for multiple comparisons. DHA half-lives are reported with their corresponding 95% confidence intervals.

The rate of DHA loss from the tissue DHA pool (*J*ₒᵤₜ), referred to as the DHA turnover rate, was calculated using the following equation, as previously described (6, 28, 37):

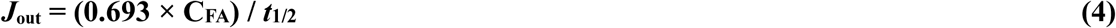

where C_FA represents the baseline DHA concentration of the respective tissue lipid pool and *t*_1/2_ represents the experimentally derived DHA half-life. *J*ₒᵤₜ is expressed as nmol/g tissue/day for brain and liver and nmol/mL plasma/day for plasma. Under steady-state conditions, where tissue DHA pool size remains constant, the rate of DHA loss is assumed to approximate the rate of DHA incorporation (27). The lower and upper 95% confidence limits for *J*ₒᵤₜ were calculated from the upper and lower 95% confidence limits of the DHA half-life, respectively, while holding baseline tissue DHA concentration constant. To compare *J*ₒᵤₜ between dietary groups, Equation 4 was incorporated into the one-phase exponential decay model, allowing *J*ₒᵤₜ to be estimated directly by nonlinear regression using the baseline DHA concentration for each group. Differences in *J*ₒᵤₜ between each chia-ALA-only group and the DHA reference group were assessed using pairwise extra sum-of-squares F-tests.

### 2.9 Two-source isotope mixing model

The relative contributions of preformed dietary DHA and ALA-derived DHA to plasma DHA in the reference group were estimated using a two-source carbon isotope mixing model. The fraction of plasma DHA attributed to preformed dietary DHA was calculated as follows:

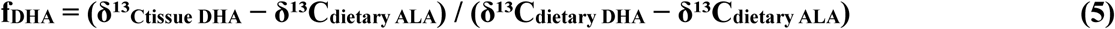

where f_DHA_ represents the estimated fraction of plasma DHA derived from preformed dietary DHA, and the fraction attributed to ALA-derived DHA was calculated as:

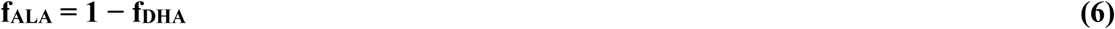

Calculations were performed using the measured carbon isotope signatures of dietary DHA (+13.81 mUr) and ALA (−36.51 mUr), together with the fitted plasma DHA δ¹³C plateau (−2.39 mUr) from the reference group. These estimates assumed negligible isotopic fractionation during the conversion of ALA to DHA and isotopic steady state and were therefore interpreted as apparent rather than definitive source contributions.

### 2.10 Estimated dietary ALA-to-DHA conversion and plasma DHA appearance

Plasma fractional conversion rates of dietary ALA to DHA were estimated for each of the five ALA-only dietary groups (0.2%, 0.9%, 1.8%, 4.5%, and 9% ALA) using plasma DHA turnover rates (*J*ₒᵤₜ) and estimated daily dietary ALA intake as previously described (22). Daily dietary ALA intake (mg/day) was calculated using the measured ALA content of each experimental diet, assuming an estimated daily food intake of 3 g per mouse, rather than directly measured individual food consumption, and a dietary fat content of 10% by weight.

Total plasma DHA appearance (mg/day) was estimated by multiplying plasma *J*ₒᵤₜ (nmol/mL/day) by the estimated total plasma volume (mL) and converting from nmol to mg using the molecular weight of DHA (328.49 g/mol). Total plasma volume was estimated using a published value of 6.7 mL per 100 g body weight (38), corresponding to 1.675 mL for a representative 25 g mouse. Apparent plasma fractional conversion rates were calculated as follows:

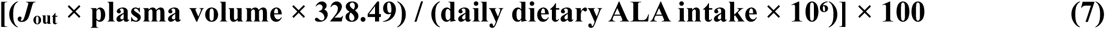

where *J*ₒᵤₜ is expressed in nmol/mL/day, plasma volume in mL, and daily dietary ALA intake in mg/day. Under steady-state conditions, these estimates represent total plasma DHA appearance relative to dietary ALA intake rather than direct measurements of newly synthesized DHA. The 95% confidence intervals for apparent fractional conversion were derived by applying Equation 7 to the lower and upper confidence limits of plasma *J*ₒᵤₜ, while treating estimated food intake and plasma volume as fixed values.

For the reference group, which contained both dietary ALA and preformed DHA, total plasma DHA appearance was estimated using the same approach but expressed relative to an estimated daily preformed dietary DHA intake of 2.94 mg/day. This estimate was based on the measured DHA proportion of 0.98% of total fatty acids in the diet, an assumed daily food intake of 3 g per mouse, and a dietary fat content of 10% by weight, assuming that total fatty acid mass approximated total dietary fat mass. This was calculated by substituting daily dietary DHA intake for daily dietary ALA intake in Equation 7. Unlike the ALA-only groups, this value represents plasma DHA appearance relative to preformed dietary DHA intake and should not be interpreted as a measure of ALA-to-DHA conversion.

Apparent fractional conversion rates and plasma DHA appearance relative to dietary DHA intake were reported descriptively. These calculations were based on assumed daily food intake and estimated plasma volume and should therefore be interpreted as approximate values rather than direct measurements of dietary ALA-to-DHA conversion.

GraphPad Prism 9.2.0 (GraphPad Software, Boston, MA, USA) was used for statistical analyses and nonlinear regression modeling.

## 3. Results

### 3.1 DHA concentrations in plasma, liver, and brain

DHA concentrations in plasma, liver, and brain were measured throughout the 168-day study period (Figure 2A-C). A significant effect of diet, time, and diet-by-time interaction was observed for DHA concentrations in plasma (*p* < 0.0001) and brain (*p* < 0.0001). Liver DHA concentrations were also significantly affected by diet and time (both *p* < 0.0001), with a significant diet-by-time interaction (*p* = 0.0005). DHA concentrations ranged from approximately 77.7 to 993.9 nmol/mL in plasma, 1.8 to 13.2 μmol/g in liver, and 16.0 to 22.6 μmol/g in brain. Following the significant diet-by-time interactions, Dunnett’s multiple comparisons tests were used to compare each ALA diet with the DHA reference diet at each time point.

**Figure 2.**
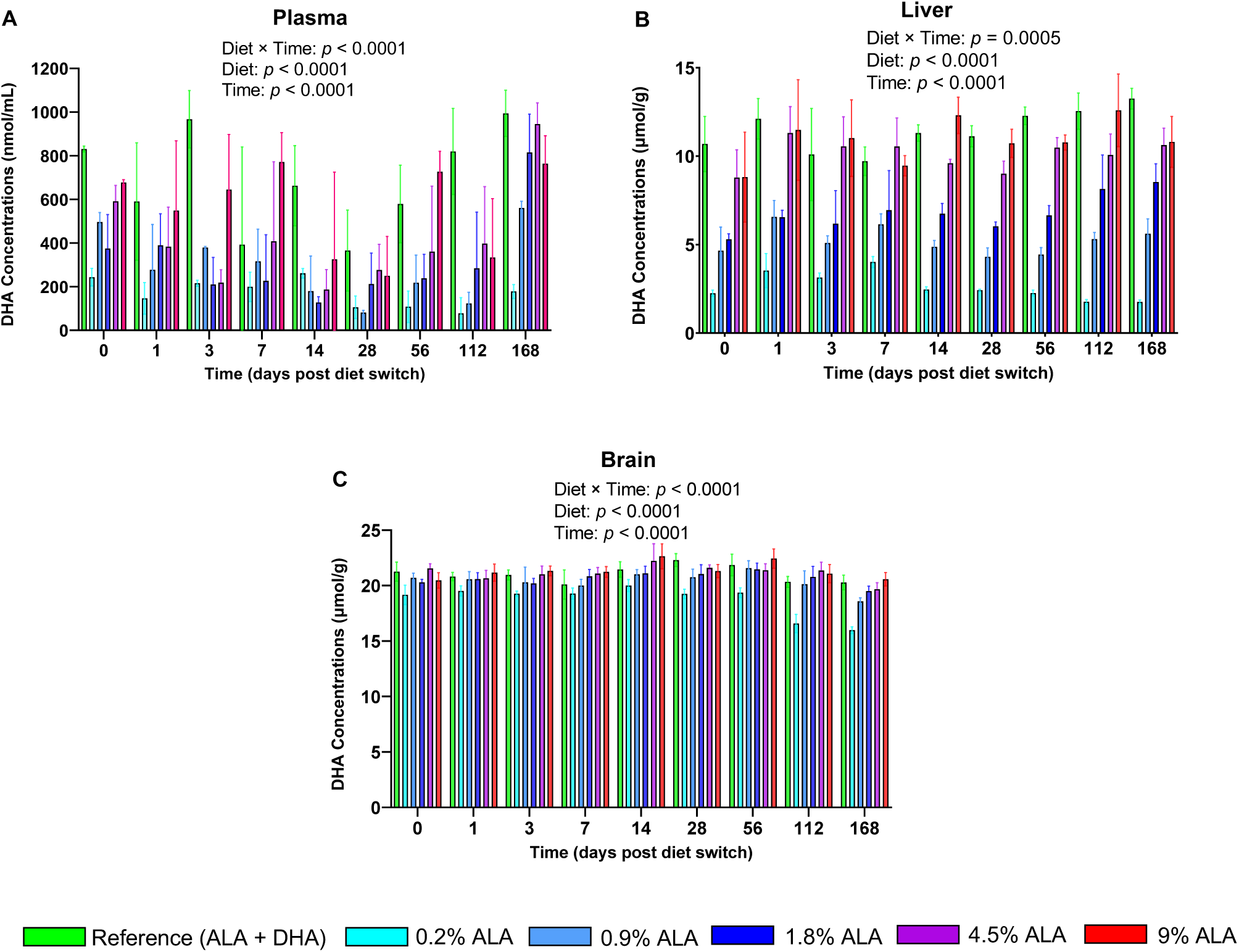
Plasma (A), liver (B), and brain (C) DHA concentrations in mice consuming diets containing 0.2%, 0.9%, 1.8%, 4.5%, or 9% chia-ALA, or the reference diet containing 1.8% ALA and 0.9% DHA, as a percentage of total dietary fat. Data are presented as means ± SE (*n* = 3-4 per diet per time point) and were analyzed by two-way ANOVA for the effects of diet, time, and the diet × time interaction. Following a significant diet × time interaction, Dunnett’s multiple comparisons tests were used to compare each ALA diet with the DHA reference diet at each time point. *P* < 0.05 was considered statistically significant. ALA, α-linolenic acid; DHA, docosahexaenoic acid. See text for statistical comparisons of tissue DHA concentrations.

In the plasma, DHA concentrations at day 0 were significantly lower in the 0.2%, 0.9%, and 1.8% ALA groups compared with the reference (*p* < 0.0001, *p* = 0.0326, and *p* = 0.0014, respectively). At day 1, plasma DHA concentrations were significantly lower in the 0.2% (*p* = 0.0020) and 0.9% ALA groups (*p* = 0.0496), while at day 3, concentrations were significantly lower in the 0.2%, 0.9%, 1.8%, and 4.5% ALA groups (all *p* < 0.0001). At day 7, plasma DHA concentration was significantly higher in the 9% ALA group (*p* = 0.0206), while at day 14, concentrations were significantly lower in all ALA groups compared with the reference (all *p* < 0.05). No significant differences were observed at day 28. At day 56, plasma DHA concentrations were significantly lower in the 0.2%, 0.9%, and 1.8% ALA groups (all *p* < 0.05), whereas at day 112, concentrations were significantly lower in all ALA groups (all *p* < 0.01) compared to the DHA reference group. At day 168, plasma DHA concentrations were significantly lower in the 0.2% (*p* < 0.0001) and 0.9% ALA groups (*p* = 0.0027), whereas the 1.8%, 4.5%, and 9% ALA groups did not differ from the reference.

In the liver, DHA concentrations in the 0.2%, 0.9%, and 1.8% ALA groups were significantly lower than the reference at all time points (all *p* < 0.05). The 4.5% ALA group did not differ significantly from the reference at days 0, 1, 3, 7, 14, or 56, but had significantly lower DHA concentrations at days 28 (*p* = 0.0482), 112 (*p* = 0.0145), and 168 (*p* = 0.0084). The 9% ALA group did not differ significantly from the reference from day 0 through day 112 but had a significantly lower DHA concentration at day 168 (*p* = 0.0162).

In the brain, DHA concentration at day 0 was significantly lower in the 0.2% ALA group compared with the reference (p = 0.0002), whereas the remaining ALA groups did not differ. At day 1, DHA concentration was also significantly lower in the 0.2% ALA group (p = 0.0446). At days 3 and 14, DHA concentration remained significantly lower in the 0.2% ALA group compared with the reference (p = 0.0044 and p = 0.0196, respectively). No significant differences were observed at day 7. At day 28, DHA concentrations were significantly lower in the 0.2% (p < 0.0001) and 0.9% ALA groups (p = 0.0111). At days 56 and 112, the 0.2% ALA group remained significantly lower than the reference (both p < 0.0001), while at day 168, DHA concentrations were significantly lower in the 0.2% (p < 0.0001) and 0.9% ALA groups (p = 0.0040). Brain DHA concentrations in the 1.8%, 4.5%, and 9% ALA groups did not differ significantly from the DHA reference at any time point.

Concentrations of the other long-chain n-3 fatty acids, EPA and DPA n-3, in plasma, liver, and brain are presented in Supplemental Figure S1.

### 3.2 DHA turnover kinetics in plasma, liver, and brain

Changes in δ¹³C-DHA signatures following the dietary isotope switch are shown for plasma, liver, and brain in Figure 3A-C, respectively. δ¹³C-DHA signatures were fitted using a one-phase exponential model to determine DHA turnover kinetics, with kinetic parameters from the best-fit curves presented in Table 2.

**Figure 3.**
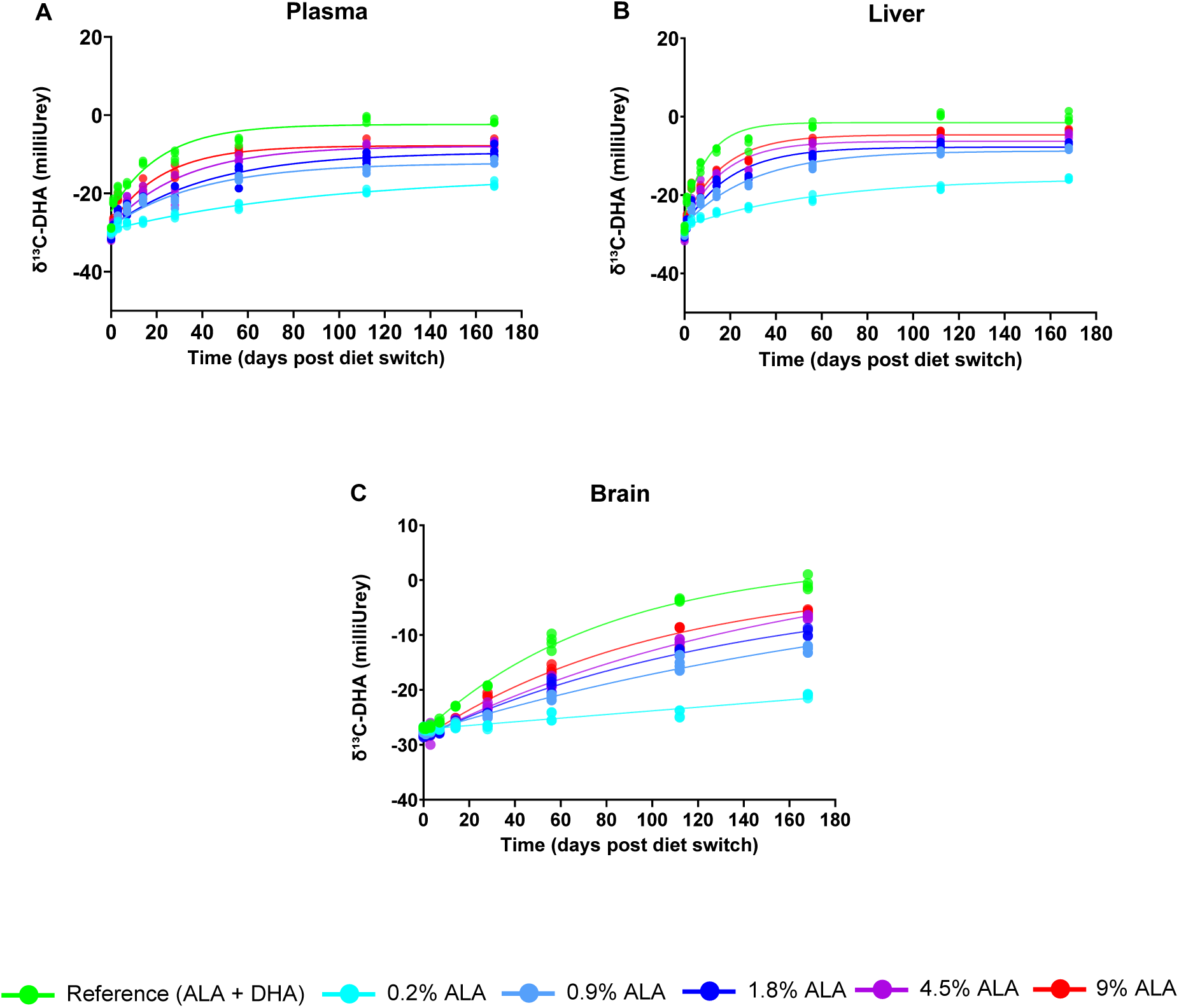
Changes in δ¹³C-DHA signatures in plasma (A), liver (B), and brain (C) following the dietary isotope switch in mice consuming diets containing 0.2%, 0.9%, 1.8%, 4.5%, or 9% ALA, or the reference diet containing 1.8% ALA and 0.9% DHA, as a percentage of total dietary fat. δ¹³C-DHA signatures were measured over the 168-day study period and fitted using a one-phase exponential model to determine tissue DHA kinetic parameters and half-lives. A reliable brain DHA half-life could not be estimated for the 0.2% ALA group. Symbols represent individual mice (n = 3–4 per diet per time point), and curves represent the fitted one-phase exponential models. Differences in half-lives among dietary groups were assessed using an extra sum-of-squares F test, followed by pairwise comparisons of each ALA diet with the DHA reference diet. *p* < 0.05 was considered statistically significant. ALA, α-linolenic acid; DHA, docosahexaenoic acid.

**Table 2.** Kinetic parameters from best-fit curves of δ¹³C-DHA signature responses following the dietary isotope switch.

| **Tissue** | **Diet** | **Y<sub>0</sub>, mUr** | **Plateau, mUr** | ***k* (day<sup>-1</sup>)** | ***t*<sub>1/2</sub>, days (95% CI)** | ***J<sub>out</sub>* (95% CI)** |
|---|---|---|---|---|---|---|
| **Plasma** | Reference (ALA + DHA) | -24.56 | -2.39 | 0.046 | 15.1 (10.3-21.8) | 38 (26-56) |
|  | 0.2% ALA | -29.25 | -15.42 | 0.011 | 65.0 (48.9-93.1)* | 3 (2-3)† |
|  | 0.9% ALA | -28.43 | -12.22 | 0.025 | 27.7 (19.6-40.4)* | 12 (9-18)† |
|  | 1.8% ALA | -28.54 | -9.48 | 0.023 | 29.8 (21.4-42.8)* | 9 (6-12)† |
|  | 4.5% ALA | -28.24 | -7.92 | 0.031 | 22.2 (15.7-31.7) | 18 (13-26)† |
|  | 9% ALA | -27.72 | -7.83 | 0.044 | 15.7 (11.4-21.9) | 30 (21-41) |
| **Liver** | Reference (ALA + DHA) | -25.28 | -1.52 | 0.096 | 7.2 (5.2-10.1) | 1027 (735-1431) |
|  | 0.2% ALA | -27.93 | -15.77 | 0.017 | 40.2 (30.1-56.4)* | 39 (28-52)† |
|  | 0.9% ALA | -27.59 | -8.75 | 0.033 | 20.9 (15.8-27.7)* | 155 (117-205)† |
|  | 1.8% ALA | -27.97 | -7.78 | 0.049 | 14.1 (10.3-19.0)* | 261 (193-355)† |
|  | 4.5% ALA | -27.69 | -6.28 | 0.060 | 11.6 (7.7-17.2) | 524 (355-795)† |
|  | 9% ALA | -26.51 | -4.65 | 0.059 | 11.7 (7.9-17.1) | 522 (357-776)† |
| **Brain** | Reference (ALA + DHA) | -27.71 | 3.65 | 0.013 | 55.4 (49.1-63.2) | 266 (233-300) |
|  | 0.2% ALA | -27.14 | n.d. | n.d. | n.d. | n.d. |
|  | 0.9% ALA | -27.82 | 3.19 | 0.004 | 163.7 (105.1-355.7)* | 88 (40-137)† |
|  | 1.8% ALA | -28.54 | -0.89 | 0.007 | 97.7 (78.1-129.2)* | 144 (109-180)† |
|  | 4.5% ALA | -28.59 | 5.55 | 0.006 | 112.0 (88.1-152.1)* | 133 (98-169)† |
|  | 9% ALA | -28.76 | -0.03 | 0.010 | 70.6 (57.8-89.4)* | 201 (159-245)† |

Kinetic parameters from best-fit curves of δ<sup>13</sup>C-DHA signature responses following the dietary isotope switch. *J*<sub>out</sub> units: plasma, nmol/mL plasma/day; liver and brain, nmol/g tissue/day. *J*<sub>out</sub>, DHA loss rate; *k*, turnover rate constant; Plateau, value of the best-fit curve at infinite time; *t*<sub>1/2</sub>, half-life; *Y*<sub>0</sub>, best-fit curve at time 0; n.d., not determined. A one-phase exponential function was used to generate kinetic parameters from best-fit curves of δ<sup>13</sup>C-DHA signatures. Values for *t*<sub>1/2</sub> and *J*<sub>out</sub> are presented with 95% confidence intervals. The 95% confidence intervals for *J*<sub>out</sub> were derived from the upper and lower limits of the DHA half-life confidence intervals, respectively, while holding baseline tissue DHA concentration constant. Differences in turnover rate constants (*k*) and DHA loss rates (*J*<sub>out</sub>) between dietary groups were assessed using pairwise extra sum-of-squares F-tests.
\*Significantly different from the DHA reference group based on a pairwise extra sum-of-squares F-test comparing half-lives (p < 0.05).
† Significantly different DHA *J*<sub>out</sub> compared with the DHA reference group based on a pairwise extra sum-of-squares F-test (p < 0.05).

In plasma, the estimated DHA half-life was 15.1 days (95% CI, 10.3–21.8) in the reference group and 65.0 (48.9–93.1), 27.7 (19.6–40.4), 29.8 (21.4–42.8), 22.2 (15.7–31.7), and 15.7 days (11.4–21.9) in the 0.2%, 0.9%, 1.8%, 4.5%, and 9% ALA groups, respectively. DHA half-lives differed significantly among dietary groups (extra sum-of-squares F-test, F(5,196) = 5.674, *p* < 0.0001). Compared with the DHA reference group, DHA half-lives were significantly different in the 0.2% (*p* < 0.0001), 0.9% (*p* = 0.0249), and 1.8% (*p* = 0.0076) ALA groups, but not in the 4.5% (*p* = 0.1277) or 9% (*p* = 0.8669) ALA groups.

In liver, the estimated DHA half-life was 7.2 days (95% CI, 5.2–10.1) in the reference group and 40.2 (30.1–56.4), 20.9 (15.8–27.7), 14.1 (10.3–19.0), 11.6 (7.7–17.2), and 11.7 days (7.9–17.1) in the 0.2%, 0.9%, 1.8%, 4.5%, and 9% ALA groups, respectively. DHA half-lives differed significantly among dietary groups (extra sum-of-squares F-test, F(5,198) = 7.571, *p* < 0.0001). Compared with the reference group, DHA half-lives were significantly different in the 0.2% (*p* < 0.0001), 0.9% (*p* < 0.0001), and 1.8% (*p* = 0.0044) ALA groups, but not in the 4.5% (*p* = 0.0708) or 9% (*p* = 0.0591) ALA groups.

In brain, the estimated DHA half-life was 55.4 days (95% CI, 49.1–63.2) in the reference group and 163.7 (105.1–355.7), 97.7 (78.1–129.2), 112.0 (88.1–152.1), and 70.6 days (57.8–89.4) in the 0.9%, 1.8%, 4.5%, and 9% ALA groups, respectively. A reliable half-life could not be estimated for the 0.2% ALA group because the change in brain δ¹³C-DHA over time was insufficient to provide a stable estimate. Brain DHA turnover kinetics differed significantly among dietary groups (extra sum-of-squares F-test, F(4,165) = 13.16, *p* < 0.0001). Compared with the reference group, fitted DHA half-lives differed significantly in the 0.9%, 1.8%, and 4.5% ALA groups (all *p* < 0.0001), as well as in the 9% ALA group (*p* = 0.0410).

### 3.3 Estimated DHA loss rates (*J*ₒᵤₜ) in plasma, liver, and brain

The estimated rate of DHA loss (*J*ₒᵤₜ) was calculated from each group’s baseline DHA concentration and the experimentally derived DHA half-life (Table 2).

In plasma, *J*ₒᵤₜ was 38 nmol/mL/day in the reference group and 3, 12, 9, 18, and 30 nmol/mL/day in the 0.2%, 0.9%, 1.8%, 4.5%, and 9% ALA groups, respectively. These values corresponded to approximately 7%, 33%, 23%, 49%, and 78% of the reference value, respectively. Pairwise extra sum-of-squares F-tests indicated significantly lower plasma DHA *J*ₒᵤₜ in the 0.2%, 0.9%, and 1.8% ALA groups (all *p* < 0.0001) and the 4.5% ALA group (*p* = 0.0048) compared with the DHA reference group. No significant difference was observed between the 9% ALA and reference groups (*p* = 0.3143).

In the liver, *J*ₒᵤₜ was 1027 nmol/g/day in the reference group and 39, 155, 261, 524, and 522 nmol/g/day in the 0.2%, 0.9%, 1.8%, 4.5%, and 9% ALA groups, respectively. These values corresponded to approximately 4%, 15%, 25%, 51%, and 51% of the reference value, respectively. Pairwise extra sum-of-squares F-tests indicated significantly lower liver DHA *J*ₒᵤₜ in the 0.2%, 0.9%, and 1.8% ALA groups (all *p* < 0.0001), as well as the 4.5% (*p* = 0.0124) and 9% (*p* = 0.0096) ALA groups, compared with the DHA reference group.

In the brain, *J*ₒᵤₜ was 266 nmol/g/day in the reference group and 88, 144, 133, and 201 nmol/g/day in the 0.9%, 1.8%, 4.5%, and 9% ALA groups, respectively. These values corresponded to approximately 33%, 54%, 50%, and 76% of the reference value, respectively. Pairwise extra sum-of-squares F-tests indicated significantly lower brain DHA *J*ₒᵤₜ in the 0.9%, 1.8%, and 4.5% ALA groups (all p < 0.0001), as well as the 9% ALA group (p = 0.0183), compared with the DHA reference group. *J*ₒᵤₜ could not be reliably estimated for the 0.2% ALA group because a reliable DHA half-life could not be established.

### 3.4 Dietary contributions to DHA and estimated plasma DHA appearance

To estimate the relative contributions of preformed dietary DHA and ALA-derived DHA to plasma DHA in the reference group, a two-source carbon isotope mixing model was applied using the measured dietary fatty acid isotope signatures and the fitted plasma DHA δ¹³C plateau (−2.39 mUr). Based on this model, approximately 67.8% of plasma DHA was attributed to preformed dietary DHA, while the remaining 32.2% was attributed to ALA-derived DHA.

Estimated percent conversion of dietary ALA to plasma DHA was calculated across the five ALA-only dietary groups using plasma DHA turnover rates and estimated daily dietary ALA intake (Table 3). The highest estimated conversion was observed in the 0.9% ALA group (0.20%), followed by the 0.2% ALA group (0.14%). Lower conversion estimates were observed at higher dietary ALA levels, with values of 0.07%, 0.06%, and 0.05% in the 1.8%, 4.5%, and 9% ALA groups, respectively. In the reference group, which contained both dietary ALA and preformed DHA, estimated daily plasma DHA appearance was equivalent to approximately 0.71% of estimated daily preformed dietary DHA intake.

**Table 3.** Estimated plasma DHA appearance relative to dietary ALA or preformed DHA intake in mice fed increasing levels of ALA.

| Dietary treatment groups | Estimated plasma DHA appearance (µg/day, 95% CI) | Estimated fractional DHA appearance (%, 95% CI) |
|---|---|---|
| Reference (ALA + DHA) | 20.97 (14.52-30.85) | 0.71 (0.49-1.05) |
| 0.2% ALA | 1.43 (0.99-1.89) | 0.14 (0.10-0.19) |
| 0.9% ALA | 6.83 (4.68-9.67) | 0.20 (0.14-0.29) |
| 1.8% ALA | 4.80 (3.34-6.67) | 0.07 (0.05-0.10) |
| 4.5% ALA | 10.17 (7.12-14.37) | 0.06 (0.04-0.09) |
| 9% ALA | 16.41 (11.80-22.76) | 0.05 (0.04-0.07) |

Values represent estimated daily plasma DHA appearance and apparent fractional conversion relative to daily dietary ALA intake, calculated using plasma DHA turnover rates (*J*<sub>out</sub>). For the reference group, which received both ALA and preformed DHA, plasma DHA appearance was expressed relative to estimated daily preformed dietary DHA intake (2.94 mg/day) rather than dietary ALA intake. Calculations assumed a daily food intake of 3 g per mouse, a dietary fat content of 10% by weight, and a plasma volume of 1.675 mL for a representative 25 g mouse. The reference group's DHA intake estimate was based on the measured DHA proportion of 0.98% of total fatty acids in the diet.

## 4. Discussion

The present study examined whether increasing dietary chia-ALA could support brain DHA concentration and turnover relative to a supplemental dose of preformed fish-DHA, while measurements in liver and plasma provided additional insight into peripheral DHA metabolism and availability. Brain DHA concentrations in mice consuming the 1.8%, 4.5%, and 9% ALA diets did not differ significantly from the DHA reference diet at any time point over the 168-day study period, whereas reductions in brain DHA concentration were primarily observed at lower ALA intakes, particularly the 0.2% ALA diet. Brain DHA turnover also increased with dietary ALA, with the estimated half-life decreasing from 163.7 days at 0.9% ALA to 70.6 days at 9% ALA, compared with 55.4 days in the DHA reference group. At 9% ALA, the brain DHA turnover rate reached approximately 76% of that observed with preformed DHA. Together, these findings indicate that increasing dietary chia-ALA can support both the concentration and turnover of DHA in the brain, with greater support at higher ALA intakes.

These findings are particularly relevant given how the low conversion of dietary ALA to DHA has traditionally been interpreted. The capacity for DHA synthesis from ALA in humans has been described as extremely limited, with tracer studies based on the disappearance of labelled ALA and its appearance in downstream long-chain PUFA generally estimating ALA-to-DHA conversion at less than 0.5%, and in many studies at less than 0.1% (11, 39). Furthermore, even relatively large increases in dietary ALA have generally been reported to have little effect on plasma DHA concentrations (10, 11). Consistent with these reports, estimated percent conversion of dietary ALA to plasma DHA in the present study was also low, ranging from 0.05% to 0.2% across the five ALA-only diets.

This low fractional conversion has contributed to the view that ALA may provide only a limited source of DHA and that preformed DHA may therefore be important for maintaining adequate DHA levels. However, these estimates largely reflect the appearance of labelled DHA in circulation and do not directly indicate whether the amount of DHA synthesized from ALA is sufficient to replace the DHA utilized by individual tissues such as the brain. The adult human brain has been estimated to incorporate only approximately 2.4-3.8 mg of DHA per day (1, 31). Consequently, even a relatively small fractional conversion of dietary ALA could potentially provide a physiologically meaningful amount of DHA to tissues. Consistent with this concept, previous work in adult rats demonstrated that DHA synthesis from ALA was approximately threefold greater than the rate of DHA uptake into the brain, suggesting that ALA-derived DHA may contribute meaningfully to meeting brain DHA requirements (40). However, because DHA is also required by peripheral tissues, not all DHA synthesized from ALA would necessarily be available for brain uptake. Therefore, although the estimated appearance of ALA-derived DHA in plasma is low when expressed as a percentage of dietary ALA intake (11, 39), its physiological significance should also be considered in relation to the amount of DHA required to maintain the brain DHA pool and the competing demands of other tissues (1). This may be particularly important in the brain, where DHA turnover is relatively slow compared with peripheral tissues and is influenced by dietary fatty acid availability.

As expected, brain DHA turnover was relatively slow across dietary groups compared to the plasma and the liver. The estimated brain DHA half-life decreased with increasing dietary ALA, reaching 70.6 days in the 9% ALA group compared with 55.4 days in the DHA reference group. These estimates are broadly consistent with previous studies reporting relatively slow brain DHA turnover in rodents, with half-lives of approximately 30-65 days depending on dietary conditions and experimental approach. These estimates have been obtained using different methodologies, including intracerebroventricular radiotracer administration and dietary carbon-isotope switch approaches (23, 24, 27–29). DHA is an important structural component of neuronal membrane phospholipids, and DHA released during phospholipid remodeling can be recycled and reincorporated into membrane lipids rather than being irreversibly lost (25). Consequently, only a relatively small fraction of the total brain DHA pool needs to be replaced over time. This conservation of brain DHA may help explain how relatively low synthesis of DHA from ALA can make a meaningful contribution to maintaining the brain DHA pool.

Furthermore, our research question may be particularly relevant for individuals consuming vegetarian or vegan diets, in which intake of preformed DHA may be low or absent. The Scientific Foundation for the Dietary Guidelines for Americans 2025-2030 recently stated that “because plant-based ALA is converted to EPA and DHA inefficiently, vegans and vegetarians may not achieve adequate long-chain omega-3 levels from food alone,” and identified algal DHA/EPA supplementation as an effective way to meet these needs (41). However, previous work demonstrated that brain DHA turnover rates in mice consuming Ahiflower oil, a plant-derived source of ALA and stearidonic acid (SDA), and flaxseed oil, a source of ALA alone, were approximately 68% and 35%, respectively, of those observed in mice consuming preformed DHA ethyl ester oil, with significantly slower turnover observed in the flaxseed oil group (42).

These findings suggest that plant-derived omega-3 fatty acids may contribute to maintaining brain DHA turnover, although the extent of this contribution may depend on the dietary source. Understanding the extent to which dietary ALA can support brain DHA concentration and turnover may therefore help inform the role of ALA in populations consuming little or no preformed DHA. The present study extends these findings by examining increasing doses of dietary chia-ALA without SDA or preformed DHA in the ALA-only diets. Increasing dietary ALA supported brain DHA concentration and turnover, suggesting that low reported fractional conversion of ALA to DHA in circulation may not necessarily indicate an inability of dietary ALA to contribute meaningfully to brain DHA concentration and turnover.

An important consideration related to the dietary composition of our study is that the chia-ALA diets contained no preformed DHA. Previous studies have shown that dietary DHA can downregulate DHA synthesis from ALA, with tracer studies demonstrating reduced accumulation of DHA synthesized from ALA when preformed DHA is provided in the diet (2, 27, 43). In the present study, in the absence of dietary DHA, DHA concentration and turnover generally increased with increasing dietary ALA. This suggests that, in the absence of preformed DHA, increasing dietary ALA may make a greater contribution to tissue DHA turnover. Another important consideration is that the reference diet contained 0.9% DHA and was designed to model a relatively high supplemental DHA intake of approximately 500 mg/day in humans, comparable to the ISSFAL recommendation of 500 mg/day EPA+DHA (44). This represents a substantially greater DHA intake than typical habitual intakes of approximately 60 mg/day (8). The study therefore did not compare increasing ALA against a low or typical DHA intake, but against a relatively high intake of preformed DHA. Notably, at 4.5% dietary ALA, corresponding to an approximate human dietary intake of 2.5 g ALA/day, DHA half-lives in plasma and liver did not differ significantly from the DHA reference group, and brain DHA concentrations did not differ significantly at any time point. However, estimated DHA loss rates in plasma and liver remained significantly lower than those of the reference group. Together, these aspects of the dietary design provide important context for interpreting the magnitude of the ALA response, particularly the ability of higher chia-ALA intakes to support brain DHA concentration and turnover compared to a relatively high intake of preformed DHA. Interestingly, the DHA reference diet contained both preformed DHA and ALA, raising the possibility that a proportion of plasma DHA was synthesized from dietary ALA. Using a two-source isotope mixing model, approximately 68% of plasma DHA was estimated to originate from preformed dietary DHA, while the remaining 32% was attributed to ALA-derived DHA. Although these estimates assume negligible isotopic fractionation and isotopic steady state, they suggest that dietary ALA may contribute to the circulating DHA pool even when preformed DHA is available. Higher dietary DHA concentrations used in previous studies may explain why they reported negligible DHA synthesis from ALA (2, 27). Further studies examining the dose-dependent effects of preformed dietary DHA on DHA synthesis from ALA are therefore needed.

Tissue-specific differences were observed in response to increasing dietary ALA. Brain DHA concentrations were relatively well maintained at higher ALA intakes, whereas liver DHA concentrations showed a greater apparent response to dietary ALA, consistent with tighter regulation of the brain DHA pool. This finding is consistent with previous work demonstrating that dietary DHA supplementation significantly increased DHA levels in peripheral tissues without significantly altering brain DHA concentrations (27, 34). The greater responsiveness of liver DHA is consistent with its central role in converting ALA to longer-chain n-3 fatty acids and supplying DHA to the circulation (30). Plasma DHA was more variable across time, likely reflecting its greater sensitivity to recent dietary intake and feeding status (45, 46). DHA turnover also differed among tissues, consistent with more rapid DHA metabolism and exchange in peripheral tissues, whereas the brain DHA pool is more tightly regulated and turns over considerably more slowly, as previously stated.

The estimated rate of DHA loss (*J*ₒᵤₜ) was a key outcome of the present study, providing a quantitative measure of DHA turnover by integrating tissue DHA concentration with turnover kinetics. *J*ₒᵤₜ estimates the amount of DHA leaving the tissue DHA pool per unit time and, under steady-state conditions, approximates the amount of DHA that must be replaced to maintain that pool (25, 47). Therefore, *J*ₒᵤₜ provides a physiologically relevant estimate of the DHA replacement requirement, allowing us to assess the extent to which increasing dietary ALA supports brain DHA turnover relative to the reference diet. Variations in brain DHA turnover across dietary chia-ALA intakes may reflect adaptive regulation of DHA metabolism in response to dietary fatty acid availability. Importantly, lower DHA turnover rates do not necessarily indicate inadequate brain DHA status, particularly when brain DHA concentrations are maintained. At the highest chia-ALA intake, estimated DHA loss reached approximately 76% of the reference value in brain and 78% in plasma, while liver reached approximately 51% of the reference. Despite the low estimated conversion of dietary ALA to plasma DHA (<0.5%), consistent with previous reports, the highest ALA intake supported a substantial proportion of the brain DHA turnover observed with preformed DHA. These findings highlight an important distinction between the fraction of dietary ALA appearing as DHA in circulation and the amount of DHA required to maintain tissue DHA turnover. Furthermore, estimated daily plasma DHA appearance in the reference group represented only 0.71% of preformed dietary DHA intake. Together, these findings suggest that low fractional DHA appearance in plasma, whether relative to dietary ALA or preformed DHA intake, may not adequately reflect the contribution of dietary fatty acids to brain DHA maintenance (22, 40).

Several limitations and future directions should be considered. First, only male C57BL/6J mice were included in the present study. Although sex-dependent differences in n-3 PUFA metabolism have been reported, a recent study did not detect sex differences in brain DHA turnover, although the authors noted that the study duration limited accurate characterization of brain DHA kinetics (48). Future studies including females would determine whether the brain ALA dose-response observed here is consistent between sexes. Second, 9% chia-ALA was the highest dietary ALA level included in the study. Including higher ALA intakes could help further define the upper end of the dose-response and determine whether brain DHA turnover continues to increase, resulting in a shorter half-life, or eventually reaches a plateau. At the opposite end of the dose-response, the change in brain δ¹³C-DHA at 0.2% chia-ALA was insufficient to reliably estimate DHA turnover and half-life. Therefore, turnover could not be fully characterized at the lowest ALA intake. However, the lower brain DHA concentrations observed at this intake are consistent with previous studies demonstrating reductions in brain DHA at very low dietary ALA intakes of approximately 0.2-0.25% of total fatty acids (40, 49, 50). Third, dietary linoleic acid (LA) should also be considered because LA and ALA share enzymes involved in their conversion to longer-chain PUFA and therefore have the potential to compete within these pathways (40). Recent work from our laboratory demonstrated that dietary LA intake was more consistently associated with peripheral DHA turnover than the source of plant-derived n-3 PUFA, although no significant differences in forebrain DHA turnover were detected (51). In the present study, LA remained relatively consistent across the diets at approximately 29-32% of total fatty acids, making it unlikely that differences in LA were responsible for the observed ALA dose-response in this study. Future studies examining the effects of dietary ALA across a range of LA intakes would help determine whether LA availability influences brain DHA concentration and turnover. Fourth, plasma DHA concentrations varied throughout the study period, suggesting that steady-state conditions may not have been consistently maintained. As the calculation of *J*ₒᵤₜ assumes steady-state conditions when interpreting DHA loss as replacement, plasma *J*ₒᵤₜ estimates should be interpreted cautiously. Lastly, dietary ALA intake was estimated assuming a daily food consumption of 3 g per mouse, rather than measured directly. Therefore, the estimated fractional conversion rates may vary depending on how much food the mice actually consumed. However, assuming the daily food consumption was between 2 and 4 g per mouse, all estimated fractional conversion rates remained below 0.5%, suggesting that the overall interpretation was not substantially affected by this assumption.

Overall, the present findings indicate that increasing dietary chia-ALA can support brain DHA concentration and turnover. Several ALA intakes maintained brain DHA concentrations that were not significantly different from those achieved with the DHA reference, while at the highest ALA intake, the brain DHA turnover rate reached approximately 76% of that observed with the reference. These findings suggest that the contribution of dietary chia-ALA to brain DHA turnover may be greater than would be predicted from the low apparent fractional conversion of ALA to DHA. The physiologically relevant question may therefore be not simply what percentage of dietary ALA is converted to DHA, but whether sufficient DHA is produced and made available to replace what the brain uses.

## Funding

This work was supported by Benexia S.A. (Chile).

## Abbreviations

ALA: α-linolenic acid
ANOVA: analysis of variance
BF₃: boron trifluoride
CI: confidence interval
CSIA: compound-specific isotope analysis
DHA: docosahexaenoic acid
DPA n-3: n-3 docosapentaenoic acid
EPA: eicosapentaenoic acid
FA: fatty acid
FAME: fatty acid methyl ester
FID: flame ionization detection
GC: gas chromatography
GC-C-IRMS: gas chromatography-combustion-isotope ratio mass spectrometry
GC-FID: gas chromatography-flame ionization detection
HPLC: high-performance liquid chromatography
IRMS: isotope ratio mass spectrometry
LA: linoleic acid
PBS: phosphate-buffered saline
PUFA: polyunsaturated fatty acid
SDA: stearidonic acid
SE: standard error
U-¹³C-ALA: uniformly carbon-13-labelled α-linolenic acid
U-¹³C-DHA: uniformly carbon-13-labelled docosahexaenoic acid

## Notes

### Competing Interest Statement

Richard P. Bazinet has received industrial grants, including those matched by the Canadian government, and/or travel support or consulting fees largely related to work on brain fatty acid metabolism or nutrition from Arctic Nutrition, Benexia S.A, Bunge Ltd., Dairy Farmers of Canada, DSM, Fonterra Inc, Mead Johnson, Natures Crops International, Nestec Inc., Pharmavite, Sancero Inc., and Spore Wellness Inc. Moreover, Dr. Bazinet is on the executive of the International Society for the Study of Fatty Acids and Lipids and held a meeting on behalf of Fatty Acids and Cell Signaling, both of which rely on corporate sponsorship. Dr. Bazinet has given expert testimony in relation to supplements and the brain. Sandra Gillot and Carolina Chica Castaneda are employees of Benexia S.A. The remaining authors declare no competing interests.

