## Supplemental Material for "Chia Oil-Derived α-Linolenic Acid Supports Brain Docosahexaenoic Acid Concentrations with Turnover Approaching That of Preformed DHA in Mice"

### Supplemental Materials

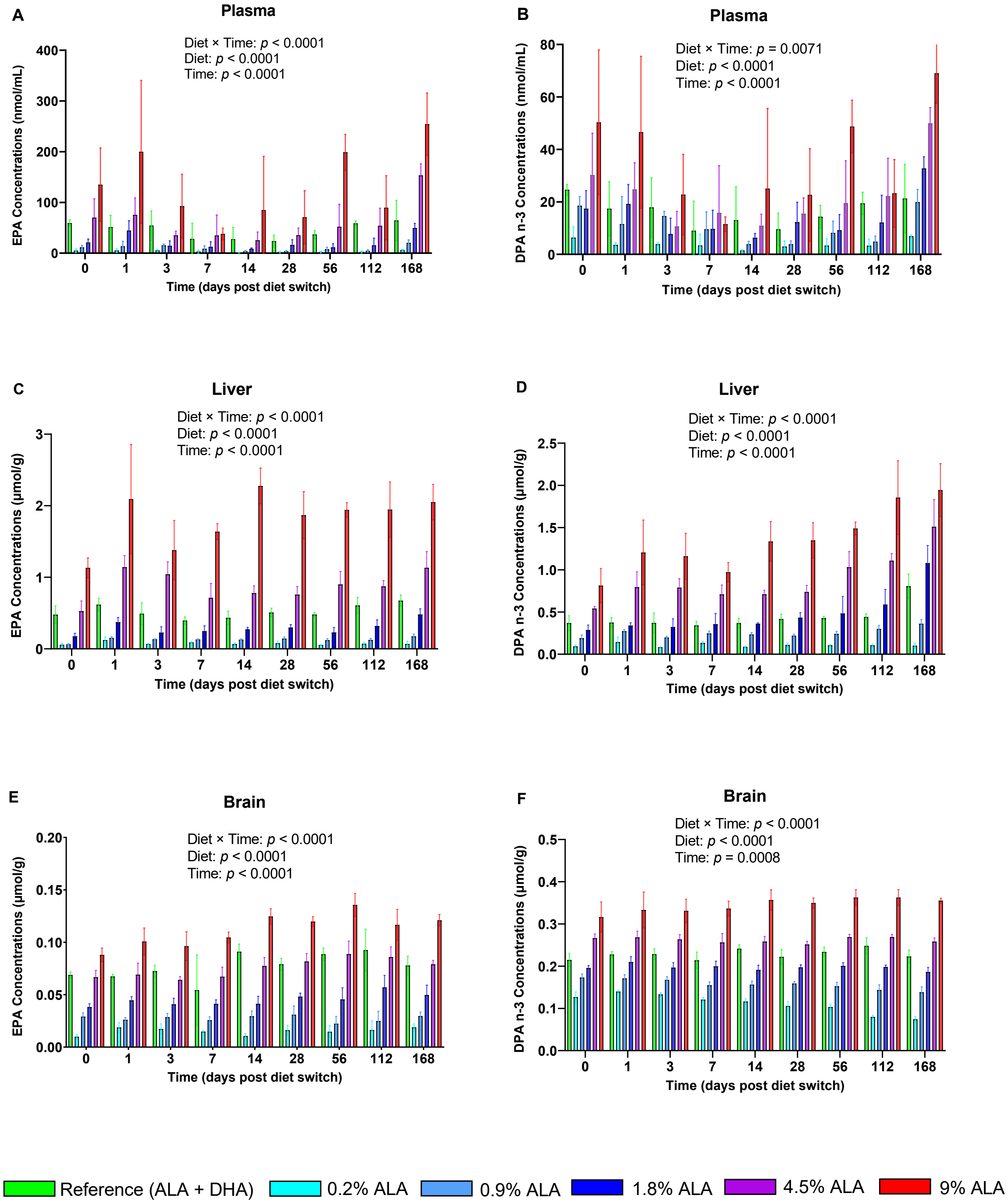



**Supplemental Figure S1.** Plasma (A, B), liver (C, D), and brain (E, F) EPA and DPA n-3 concentrations in mice consuming diets containing 0.2%, 0.9%, 1.8%, 4.5%, or 9% chia oil-derived ALA, or the reference diet containing 1.8% ALA and 0.9% DHA, as a percentage of total dietary fat. EPA concentrations are shown in panels A, C, and E, and DPA n-3 concentrations in panels B, D, and F. Data are presented as means ± SE ($n$ = 3–4 per diet per time point) and were analyzed by two-way ANOVA for the effects of diet, time, and the diet × time interaction. $p < 0.05$ was considered statistically significant. ALA, α-linolenic acid; DHA, docosahexaenoic acid; EPA, eicosapentaenoic acid; DPA n-3, n-3 docosapentaenoic acid; SE, standard error.

#### Supplemental Table S1. Fatty acid composition and $\delta^{13}C$ signatures of the pre-switch diets

| Fatty acid | Reference diet (1.8% ALA + 0.9% DHA) | (0.2% ALA) | (0.9% ALA) | (1.8% ALA) | (4.5% ALA) | (9% ALA) |
|---|---|---|---|---|---|---|
| 10:0 | 0.52 ± 0.13 | 1.39 ± 0.47 | 1.24 ± 0.75 | 0.67 ± 0.31 | 0.11 ± 0.06 | 0.49 ± 0.24 |
| 12:0 | 25.52 ± 0.44 | 25.15 ± 4.28 | 27.46 ± 1.46 | 25.53 ± 1.8 | 23.03 ± 1.62 | 19.78 ± 1.21 |
| 14:0 | 13.37 ± 0.05 | 14.4 ± 0.68 | 13.58 ± 0.28 | 13.67 ± 0.23 | 12.86 ± 0.19 | 10.7 ± 0.07 |
| 15:0 | 0.04 ± 0 | 0.04 ± 0 | 0.04 ± 0 | 0.04 ± 0 | 0.04 ± 0 | 0.04 ± 0 |
| 16:0 | 10.39 ± 0.07 | 10.91 ± 0.76 | 10.34 ± 0.32 | 10.58 ± 0.33 | 10.52 ± 0.26 | 9.94 ± 0.21 |
| 17:0 | 0.04 ± 0.02 | 0.04 ± 0.02 | 0.02 ± 0.01 | 0.01 ± 0 | 0.01 ± 0 | 0.01 ± 0 |
| 18:0 | 9.07 ± 0.07 | 9.76 ± 0.73 | 9.08 ± 0.3 | 9.17 ± 0.28 | 8.93 ± 0.2 | 8.01 ± 0.16 |
| 20:0 | 0.24 ± 0 | 0.24 ± 0.02 | 0.23 ± 0.01 | 0.24 ± 0.01 | 0.25 ± 0.01 | 0.26 ± 0.01 |
| 22:0 | 0.11 ± 0 | 0.11 ± 0.01 | 0.11 ± 0 | 0.11 ± 0 | 0.11 ± 0 | 0.11 ± 0 |
| 24:0 | 0.07 ± 0 | 0.07 ± 0.01 | 0.08 ± 0 | 0.08 ± 0 | 0.08 ± 0 | 0.09 ± 0 |
| ***SFAs*** | *59.36 ± 0.37* | *62.12 ± 2.54* | *62.17 ± 1.27* | *60.11 ± 1.26* | *55.94 ± 0.91* | *49.42 ± 0.99* |
| 14:1 | 0.02 ± 0 | 0.03 ± 0 | 0.02 ± 0 | 0.02 ± 0 | 0.02 ± 0 | 0.02 ± 0 |
| 16:1n-7 | 0.11 ± 0 | 0.11 ± 0 | 0.11 ± 0 | 0.11 ± 0.01 | 0.11 ± 0 | 0.11 ± 0 |
| 16:1n-9 | 0.02 ± 0 | 0.02 ± 0 | 0.02 ± 0 | 0.02 ± 0 | 0.02 ± 0 | 0.02 ± 0 |
| 18:1n-7 | 0.37 ± 0.01 | 0.37 ± 0.03 | 0.36 ± 0.01 | 0.38 ± 0.01 | 0.42 ± 0.01 | 0.45 ± 0 |
| 18:1n-9 | 6.02 ± 0.04 | 6.03 ± 0.43 | 5.86 ± 0.19 | 6.09 ± 0.2 | 6.29 ± 0.14 | 6.73 ± 0.15 |
| 20:1n-9 | 0.08 ± 0 | 0.07 ± 0.01 | 0.07 ± 0 | 0.08 ± 0 | 0.08 ± 0 | 0.09 ± 0 |
| 22:1n-9 | 0.01 ± 0 | 0.01 ± 0 | 0.02 ± 0 | 0.02 ± 0 | 0.02 ± 0.01 | 0.02 ± 0.01 |
| 24:1n-9 | 0.06 ± 0 | 0.06 ± 0 | 0.06 ± 0 | 0.02 ± 0.02 | 0.04 ± 0.02 | 0.06 ± 0 |
| ***MUFAs*** | *6.68 ± 0.05* | *6.69 ± 0.47* | *6.52 ± 0.21* | *6.74 ± 0.24* | *7 ± 0.18* | *7.5 ± 0.15* |
| 18:2n-6 | 30.74 ± 0.28 | 30.9 ± 2.08 | 30.2 ± 1.02 | 30.86 ± 0.95 | 31.15 ± 0.62 | 32.17 ± 0.62 |
| 20:2n-6 | 0.01 ± 0 | 0.01 ± 0 | 0.01 ± 0 | 0.01 ± 0 | 0.01 ± 0 | 0.02 ± 0 |
| ***n-6 PUFAs*** | *30.75 ± 0.28* | *30.9 ± 2.07* | *30.21 ± 1.02* | *30.88 ± 0.95* | *31.17 ± 0.62* | *32.19 ± 0.62* |
| 18:3n-3 | 2.26 ± 0.02 | 0.31 ± 0.02 | 1.1 ± 0.04 | 2.27 ± 0.07 | 5.88 ± 0.11 | 10.88 ± 0.22 |
| $\delta^{13}C$ *18:3n-3* | *-35.57 ± 0.51* | *-31.9 ± 0.67* | *-32.5 ± 1.13* | *-31.5 ± 0.97* | *-32.2 ± 0.47* | *-32.1 ± 0.02* |
| 20:5n-3 | 0.01 ± 0 | 0.01 ± 0 | 0.01 ± 0 | 0.01 ± 0 | 0.01 ± 0 | 0.02 ± 0 |
| 22:6n-3 | 0.98 ± 0.01 | 0 ± 0 | 0 ± 0 | 0 ± 0 | 0 ± 0 | 0 ± 0 |
| $\delta^{13}C$ *22:6n-3* | *-28.09 ± 0.25* | N/A | N/A | N/A | N/A | N/A |
| ***n-3 PUFAs*** | *3.25 ± 0.03* | *0.32 ± 0.02* | *1.11 ± 0.03* | *2.29 ± 0.07* | *5.9 ± 0.12* | *10.9 ± 0.22* |

Fatty acid composition is expressed as relative percent of total fatty acids and $\delta^{13}C$ signatures are expressed in milliUrey (mUr). Values are presented as means ± SE from triplicate measurements. ALA, α-linolenic acid; DHA, docosahexaenoic acid; MUFA, monounsaturated fatty acid; PUFA, polyunsaturated fatty acid; SFA, saturated fatty acid; $\delta^{13}C$, carbon-13 isotopic signature; N/A, not applicable.
